# Expression profiling and preliminary functional screening reveal candidate *LBD* genes for downy mildew susceptibility in grapevine

**DOI:** 10.64898/2026.12.23.776333

**Authors:** Valentina Ricciardi, Elisabetta Sergi, Giuliana Maddalena, Guglielmo Puccio, Lucia Bologna, Giulia Belotti, Beatrice Lecchi, Gabriele Prevedi, David Maghradze, Francesco Sunseri, Francesco Mercati, Dario Cantù, Osvaldo Failla, Silvia Laura Toffolatti, Gabriella De Lorenzis

## Abstract

*LATERAL ORGAN BOUNDARIES DOMAIN (LBD)* transcription factors regulate plant development and stress responses, and individual family members have been implicated in disease susceptibility. However, their contribution to grapevine susceptibility to *Plasmopara viticola*, the causal agent of downy mildew, remains poorly understood. In this work, we profiled the expression of 46 *VviLBD* genes during *P. viticola* infection and across organs and developmental stages in the resistant cultivar Mgaloblishvili and the susceptible cultivar Pinot noir. Five *LBD* genes (*VviLBDIa6*, *VviLBDId4*, *VviLBDIf7*, *VviLBDIIa1* and *VviLBDIIa4*) showed contrasting infection responses between cultivars and distinct organ-, stage- and genotype-dependent expression patterns. Haplotype-resolved comparative genomics, including a second susceptible cultivar, Merlot, revealed extensive conservation of the gene family and candidate proteins, alongside localized structural variation. Cis-regulatory diversification was strongly locus dependent and most pronounced for *VviLBDId4*, whereas the remaining candidates showed transcriptional divergence despite limited proximal promoter variation. Co-expression network analysis of reference datasets linked the candidates to hormone signaling, defense, and cell-wall processes. Finally, the transient dsRNA-mediated knockdown of *VviLBDId4* and *VviLBDIIa4* in Merlot was found associated with significantly reduced *P. viticola* sporulation. Altogether, these findings expand the repertoire of putative *VviLBD* susceptibility genes, identifying potential targets for RNA-based protection and resistance breeding.

**Highlight:** Comparative expression profiling identifies five grapevine *LBD* genes as candidates for downy mildew susceptibility. dsRNA mediated knockdown of *VviLBDId4* and *VviLBDIIa4* reduces *Plasmopara viticola* sporulation.

## 1. Introduction

The *LATERAL ORGAN BOUNDARIES DOMAIN* (*LBD*) gene family encodes plant-specific transcription factors (TFs) that regulate a wide range of developmental and stress-responsive processes. First characterized in *Arabidopsis thaliana*, where 42 members were initially identified (Iwakawa *et al*., 2002; Shuai *et al*., 2002), this family has since been described across diverse plant lineages. Its evolutionary origin predates the emergence of land plants, with ancestral representatives already present in charophyte algae, whereas proteins containing the characteristic LOB domain have not been identified outside the plant kingdom (Shuai *et al*., 2002; Chanderbali *et al*., 2015). The number of *LBD* genes varies considerably among plant genomes and ploidy levels, reflecting lineage-specific expansion and diversification.

LBD proteins are characterized by a conserved N-terminal LOB domain whose structural features underpin their division into two major classes. The domain contains a C-block with a CX₂CX₆CX₃C motif involved in DNA binding, and additional conserved regions include a GAS block and a leucine-zipper-like coiled-coil motif implicated in protein-protein interactions (Shuai et al., 2002; Xu et al., 2016). Class I, the larger group, generally retains all three regions, whereas Class II displays a more divergent domain organization and lacks the canonical leucine-zipper-like motif. Further phylogenetic subdivisions vary among plant lineages, reflecting later diversification within the family (Chanderbali et al., 2015; Rong et al., 2024).

Initially characterized for their functions in lateral-organ development, LBD proteins are now known to regulate meristem activity, plant regeneration, embryogenesis, lateral root formation, photomorphogenesis, secondary growth, inflorescence and petiole development, leaf and vascular patterning, as well as anthocyanin and nitrogen metabolism and responses to abiotic and biotic stresses (Rong et al., 2024). For example, the maize Class II gene *ZmLBD5* affects growth and drought responses through hormone metabolism (Feng et al., 2022).

In grapevine (*Vitis vinifera*), substantial heterozygosity and structural variation among cultivars provide an important context for investigating gene-family diversity (Zhou *et al*., 2019; Dong *et al*., 2023). Grimplet et al. (2017) provided the first comprehensive characterization of the grapevine *LBD* gene family, originally identifying 50 genes distributed across 16 of the 19 grapevine chromosomes. Forty-three genes were assigned to Class I and seven to Class II, with further subdivision into six Class I and three Class II phylogenetic subclasses. Expression analyses based on transcriptomic datasets revealed prominent tissue- and developmental-stage specificity and implicated different *VviLBD* members in berry development and ripening, and in responses to abiotic and biotic stresses. Beyond their developmental and physiological functions, specific LBD family members contribute to plant-pathogen interactions, including disease susceptibility. Susceptibility (S) genes are host genes whose activity is exploited by adapted pathogens to facilitate infection, suppress or redirect defence responses, or sustain pathogen growth, so that their loss or modification can reduce host compatibility and confer resistance (Van Schie and Takken, 2014; Koseoglou et al., 2022). In *A. thaliana*, *LBD20* contributes to susceptibility to *Fusarium oxysporum* and modulates jasmonate-associated defence responses (Thatcher *et al*., 2012); and *CsLOB1*, a well-established example in a woody crop, is a S-gene exploited by *Xanthomonas citri* during citrus canker development (Hu *et al*., 2014). Genetic disruption of *CsLOB1,* or editing of its promoter effector-binding elements, reduces pathogen susceptibility, demonstrating that modulation of *LBD* activity can provide a viable susceptibility-based resistance strategy (Jia *et al*., 2017; Peng *et al*., 2017). Evidence for a similar role has also emerged in grapevine, where *VviLBDIf7* was identified as a candidate susceptibility gene in the interaction with *Plasmopara viticola,* the causal agent of downy mildew (Toffolatti et al., 2020). Its contribution to susceptibility was supported by RNA interference (RNAi) mediated by exogenously applied double-stranded RNA (dsRNA) in Pinot noir (Marcianò *et al*., 2021).

The involvement of *VviLBDIf7* in grapevine susceptibility to *P. viticola* raises the question of whether additional members of this family contribute to the interaction. Although previous work established the diversity and tissue specificity of grapevine *LBD* genes, the extent to which other family members contribute to downy mildew susceptibility, and how their infection-responsive expression relates to developmental and genotype-dependent variation, remains to be clarified. To address this, we combined expression profiling, comparative genomics and transient gene silencing to identify and investigate additional candidate susceptibility genes. We first examined the expression of 46 *VviLBD* genes during *P. viticola* infection in the resistant cultivar Mgaloblishvili (Toffolatti *et al*., 2018) and the susceptible cultivar Pinot noir. Expression profiling across organs and developmental stages in both cultivars provided a broader developmental context for the infection-responsive candidates. We then compared the genomic organization and phylogenetic relationships of the family across haplotype-resolved genomes of Mgaloblishvili (Ricciardi *et al*., 2025), Pinot noir cl. 123 (Paineau *et al*., 2025) and Merlot cl. 343 (Sichel *et al*., 2023), together with the PN40024 T2T reference genome (Shi *et al*., 2023), and assessed sequence conservation among the candidate proteins. Merlot was included as an additional susceptible background and used for subsequent functional screening. Predicted promoter regulatory elements and reference co-expression networks were analyzed to explore potential regulatory differences and functional associations. Finally, two selected candidates, *VviLBDId4* and *VviLBDIIa4*, were knocked down using dsRNA-mediated silencing in Merlot leaf discs to evaluate the effects on target gene expression and *P. viticola* susceptibility.

## 2. Materials and methods

### 2.1 Experimental design and sampling

#### 2.1.1 Response to *Plasmopara viticola* infection

To investigate *VviLBD* gene expression in response to *P. viticola*, a greenhouse inoculation experiment was conducted. Eight-year-old Mgaloblishvili and Pinot noir plants and plants of the interspecific hybrid Bianca, included as a resistant control for disease assessment, were maintained in the greenhouse (Department of Agricultural and Environmental Sciences, Milan, Italy), in 5-L pots containing a sand-peat mixture (7:3, v/v), with regular irrigation and fertilization. Plants were divided into two groups, one group received sterile distilled water, whereas the other was inoculated with *P. viticola*. Overall, three biological replicates were used for each treatment. For inoculation, a suspension of 5 × 10⁴ sporangia mL^-1^ was sprayed onto the abaxial surfaces of the second to fifth leaves from the shoot apex, following Toffolatti et al. (2018). Transparent plastic bags were placed over the shoots after inoculation to maintain high humidity. Leaves were sampled at 0, 12, 24, 48 and 72 hours post-inoculation (hpi) (Supplementary Table S1). Disease severity was assessed in all three genotypes seven days after sampling, whereas *VviLBD* gene expression profiling was performed only in Mgaloblishvili and Pinot noir. Three discs (2 cm in diameter) were excised from each sampled leaf for disease assessment. The remaining tissue from Mgaloblishvili and Pinot noir leaves was immediately frozen in liquid nitrogen and stored at −80 °C for RNA extraction. Three additional inoculated leaves were collected six days after inoculation for disease assessment.

#### 2.1.2 Organ development

To investigate *VviLBD* gene expression during grapevine development, samples were collected from Mgaloblishvili and Pinot noir. The 15-year-old vines, grafted onto SO4 rootstocks, were grown at the experimental station of Fondazione Riccagioia in Torrazza Coste (Pavia, Italy). During the 2021 growing season, 108 organ samples were collected in three biological replicates. They comprised: buds at E-L 1, 2, 4 and 5 (according to Eichhorn-Lorenz scale); inflorescences at E-L 14 and 23; berries at E-L 29, 32, 35 and 38; tendrils at E-L 14, 17 and 35; leaves at E-L 14, 35 and 43; primary and secondary roots (Figure S1; Supplementary Table S1). Root samples were obtained from greenhouse-grown cuttings, as described in the Supplementary File S1.1. All samples intended for gene expression analysis were immediately frozen in liquid nitrogen and stored at −80 °C.

### 2.2 Phenotyping and statistical analysis

Disease severity following *P. viticola* inoculation was assessed on leaf discs by evaluating sporangia production and was expressed as percentage of sporulating area (PSA, I%I) (Marcianò *et al*., 2021). Berry weight, longitudinal and transverse diameters, soluble solids content and skin anthocyanin content were determined at the relevant developmental stages. Measurement procedures are reported in the Supplementary File S1.2.

Phenotypic measurements from the *P. viticola* infection and berry development experiments were analyzed by one-way ANOVA, followed by post-hoc Tukey Test. Normality and homogeneity of variance were checked before analysis using the ggpubr (Kassambara, 2023) package in R. Differences were considered significant at p < 0.05. Means and standard deviations of the replicates were visualized using ggplot2 (Wickham, 2010) in R (R Core Team, 2021).

### 2.3 *VviLBD* gene expression profiling and data analysis

#### 2.3.1 TaqMan assay design and RT-qPCR

TaqMan Array Card assays (Thermo Fisher Scientific, USA; production number 000004558548; card name “VvLBD genes atlas”) were designed using coding sequences from the PN40024 12X v2 grapevine reference genome (Grimplet *et al*., 2017). Genes with high sequence similarity that could compromise gene-specific detection were excluded. Consequently, assays were successfully designed for 46 of the 50 annotated *VviLBD* genes, excluding *VviLBDIf1*, *VviLBDIf2*, *VviLBDIf3,* and *VviLBDIf4* from the analysis (Supplementary Table S2). An assay for the Ubiquitin reference gene(Fujita *et al*., 2007) was included for normalization. The manufacturer evaluated assay specificity *in silico* for Mgaloblishvili and Pinot noir using the Thermo Fisher Scientific TAQPIPE™ tool (Supplementary Table S2 and Table S3). In total, 21 TaqMan Array Cards were used to analyze 162 samples, including leaves inoculated and not inoculated with *P. viticola* and organs (buds, inflorescences, berries, tendrils, leaves, roots) at different developmental stages, in both Mgaloblishvili and Pinot noir (Supplementary File S1.3).

#### 2.3.2 Expression data analysis: response to *P. viticola* and organ atlas

Differences in individual *VviLBD* gene expression levels following *P. viticola* inoculation and across organs and developmental stages were assessed using the one-way ANOVA procedure and significance threshold described above for phenotypic data. To examine overall variation in *VviLBD* expression across samples, principal component analysis (PCA) was performed in R, and the results were visualized using ggplot2. Expression patterns of *VviLBD* genes showing significant variation during grapevine development were represented using *ggPlantmap* (Jo and Kajala, 2024) , and *magic* (Hankin, 2005). Maps of the sampled organs were created from grapevine images; the required region-of-interest (ROI) files were generated using Icy (https://icy.bioimageanalysis.org/) according to the ggPlantmap instructions.

### 2.4 Comparative and functional bioinformatic analyses

#### 2.4.1 Identification of *VviLBD* genes across grapevine genomes

To identify *VviLBD* genes in the target genotypes, analyses were performed in Pinot noir and Mgaloblishvili, as well as Merlot, used as an additional susceptible background for subsequent functional screening. The proteomes of the PN40024v5 T2T reference genome and both haplotypes of Pinot noir cl. FPS123, Merlot cl. 343 and Mgaloblishvili (grapegenomics.com) were screened using hmmscan (HMMER v3.4; http://hmmer.org/) with the LOB-domain profile PF03195. After evaluation of different criteria, domains with E-values < 1 × 10⁻⁷ were retained (Paineau *et al*., 2025). Proteins annotated in PN40024 12X v2 (Grimplet *et al*., 2017) served as references for gene nomenclature assignments. Assignments were cross-checked using BLASTP v2.17.0 (Camacho *et al*., 2009) ; E-value threshold 1 × 10⁻⁵), genomic mapping of PN40024v2 coding sequences with GMAP (Wu and Watanabe, 2005) , and phylogenetic placement. Putative additional genes suggested by GMAP were evaluated using InterProScan, UniProt and NCBI databases. The presence and structural integrity of a previously unannotated *LBD-like* locus were further investigated by protein-to-genome comparisons (Supplementary File S1.4).

#### 2.4.2 Phylogenetic reconstruction

LBD protein sequences from PN40024v2, PN40024v5 T2T, Pinot noir cl. FPS123, Merlot cl. 343 and Mgaloblishvili were aligned with MAFFT v7.525 (Katoh *et al*., 2002). Poorly represented alignment positions were removed using trimAl v1.5.1 (Capella-Gutiérrez *et al*., 2009) with a gap threshold of 0.95 (−gt 0.95). These retained positions represent presence in at least 95% of the sequences, following the conservative site-coverage criterion used by Grimplet et al. (2017). Maximum-likelihood phylogenetic inference was performed with IQ-TREE v3.0.1 (Nguyen *et al*., 2015), with ModelFinder Plus (−m MFP) selecting the Q.PLANT+I+R4 amino acid substitution model, according to the Bayesian information criterion. Branch support was evaluated with 1,000 SH-like approximate likelihood ratio test replicates and 1,000 ultrafast bootstrap replicates. Branches with SH-aLRT ≥ 80% and ultrafast bootstrap ≥ 95% were considered strongly supported. Trees were visualized and annotated using *ape* (Paradis and Schliep, 2019) and *ggtree* (Yu *et al*., 2017) R packages. Assessment of class and subclass monophyly is described in Supplementary File S1.5.

#### 2.4.3 Candidate protein sequence comparison

Full-length protein sequences assigned to each of the five candidate *VviLBD* genes were aligned independently using MAFFT (Katoh *et al*., 2002) --localpair --maxiterate 1000, without alignment trimming. Amino acid substitutions, deletions, and terminal extensions were recorded relative to the corresponding PN40024v2 reference protein and mapped with respect to the PF03195 LOB domain.

### 2.5 Regulatory and co-expression analyses of candidate S-genes

#### 2.5.1 Candidate gene promoters and transcription factor binding sites

For the selected *VviLBD* candidate S-genes, 2-kb regions upstream of the annotated 5′ gene boundary were extracted in a strand-aware manner from the Mgaloblishvili, Pinot noir, Merlot and PN40024v5 genomes. Sequences were aligned separately for each candidate with MAFFT (Katoh *et al*., 2002) , and promoter SNPs and indels were identified from the alignments. Putative transcription factor binding sites (TFBS) were predicted using FIMO (Grant *et al*., 2011), the JASPAR 2026 CORE Plants non-redundant motif collection (Ovek Baydar *et al*., 2026) , and a shared zero-order background model estimated from all promoter sequences. Hits with P < 1 × 10⁻⁴ were initially retained. A more stringent threshold of P < 1 × 10⁻⁵ and q ≤ 0.05 was applied to identify high-confidence differential sites.

FIMO hits were mapped onto promoter alignments to compare homologous TFBS positions across genotypes and assess their relationship to local sequence polymorphisms. Well-anchored internal indels that altered or removed motif-bearing sequences were interpreted as predicted TFBS absence. Sites overlapping unresolved alignment regions or upstream coding sequences were considered non-comparable.

#### 2.5.2 Candidate gene co-expression

To explore the functional context of the candidate S-genes identified from the expression analyses, their most significant co-expressed genes were retrieved using the T2T Agg GCN App in the PlantaeViz database (https://plantaeviz.tomsbiolab.com; Orduña et al., 2023).

### 2.6 dsRNA-based functional screening of *VviLBDId4* and *VviLBDIIa4* genes

*VviLBDId4* and *VviLBDIIa4* were selected for preliminary functional evaluation by dsRNA treatment on Merlot detached leaf discs. Candidate selection considered expression patterns, putative function, and predicted specificity of the designed dsRNA. Details of dsRNA design are provided in Supplementary File S1.7 and Supplementary Table S4. Furthermore, to assess whether the susceptibility-associated expression patterns identified in Pinot noir were also observed in Merlot, the transcriptional responses of the selected candidate genes were investigated in this cultivar prior to functional screening (Supplementary File S1.8).

## 3. Results

### 3.1 Contrasting *VviLBD* gene expression responses to *P. viticola* identify five candidate susceptibility genes

The role of *VviLBD* genes in response to pathogen infection was investigated in leaves experimentally inoculated with *P. viticola* sporangia. Disease severity was evaluated on leaves sampled at 12, 24, 48 and 72 hpi, as well as at 6 dai, and incubated for seven days in humid chamber. No evident disease symptoms were observed in the samples collected at 12 hpi; therefore, this time point was not included in Figure 1. Pinot noir exhibited the highest mean disease severity throughout the time course, followed by Mgaloblishvili and Bianca. In the samples collected at 24 hpi, disease severity was approximately 45% in Pinot noir and 30% in Mgaloblishvili. In the samples collected at 72 hpi, the corresponding values were approximately 49% and 24%, indicating about 50% lower severity in Mgaloblishvili. In the samples collected at 6 dai, severity reached approximately 75% in Pinot noir compared with 45% in Mgaloblishvili, corresponding to a reduction of approximately 40%. Bianca consistently exhibited the lowest severity, remaining below 10% throughout the assessed time course. Mgaloblishvili showed significantly lower severity than Pinot noir in the samples collected at 24 and 72 hpi and at 6 dai, whereas the difference between these cultivars was not significant in those collected at 48 hpi (Figure 1).

**Figure 1.**
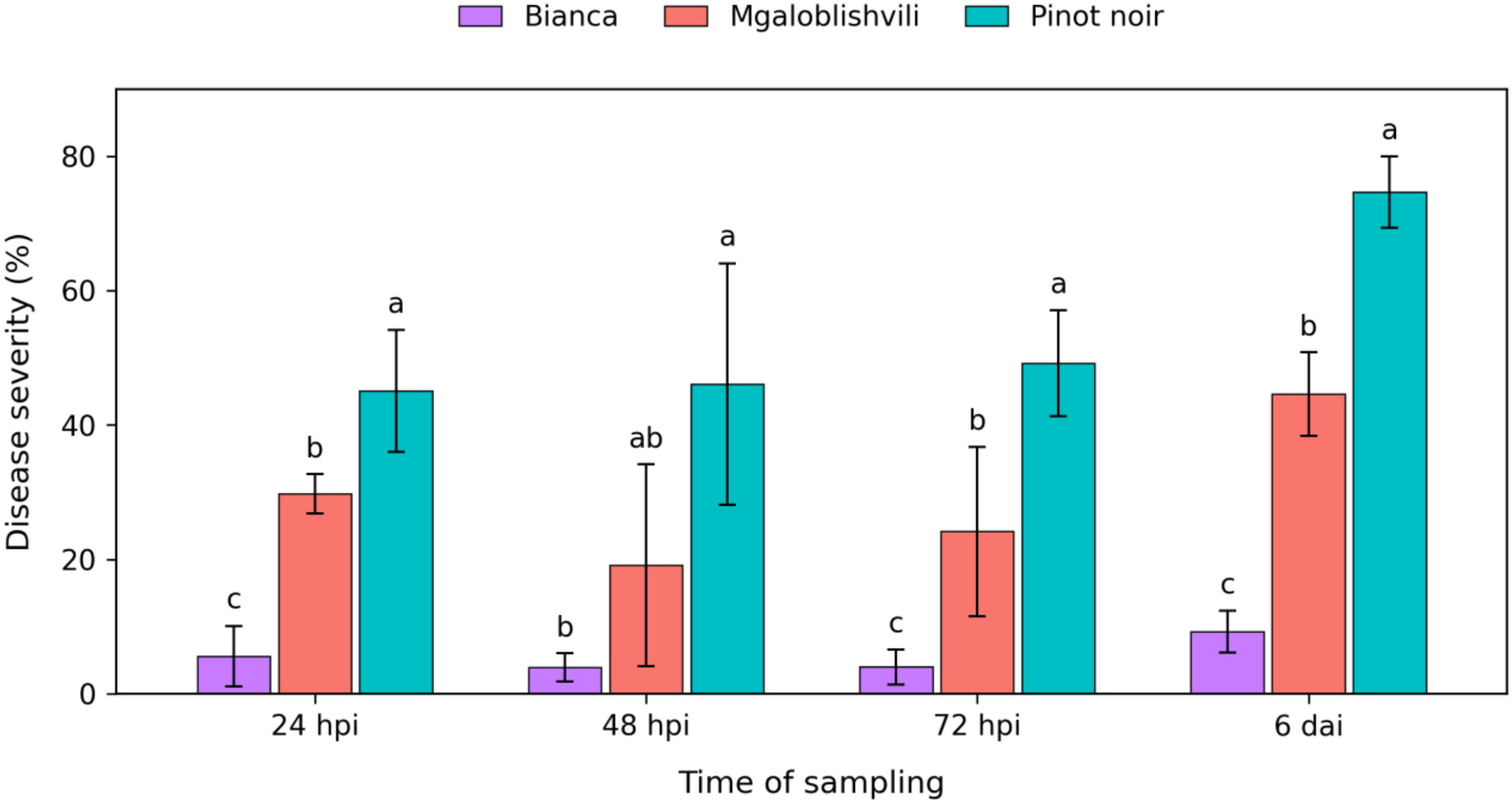
Disease severity in grapevine genotypes following *P. viticola* inoculation. Disease severity was assessed in the downy mildew-resistant cultivar Mgaloblishvili, the susceptible cultivar Pinot noir and the interspecific hybrid Bianca, included as a resistant control. Values represent the percentage of sporulating leaf area in samples collected at 24, 48 and 72 hours post-inoculation (hpi) and 6 days after inoculation (dai). Bars represent means, and error bars indicate standard deviations. Different letters indicate significant differences among genotypes within each sampling time (*p* < 0.05).

Gene expression was assessed in Mgaloblishvili and Pinot noir at 0, 12, 24, 48, and 72 hpi (Supplementary Table S5). PCA of the expression profiles of *VviLBD* genes revealed cultivar- and time-dependent patterns. The first two principal components explained 61.9% of the total variance (PC1: 47.0%; PC2: 14.9%). Mgaloblishvili samples clustered within a relatively narrow range along PC1, with temporal variation primarily captured by PC2. In contrast, Pinot noir samples showed greater dispersion, with T2 samples clearly separated towards negative PC1 values and T3 samples characterized by strongly negative PC2 scores. Differences between cultivars were particularly evident at T2, T3, and T4 (Supplementary Figure S2).

Out of the 46 genes analyzed, four (*VviLBDIc8*, *VviLBDId3*, *VviLBDIi4*, and *VviLBDIi7*) were not detected in inoculated leaves of both cultivars. Some genes were specifically undetected in inoculated leaves of Mgaloblishvili, including *VviLBDIi2*, *VviLBDIa1*, *VviLBDIf10*, *VviLBDIf9,* and *VviLBDIf8*.

In contrast, only two genes, *VviLBDIa2* and *VviLBDIi6*, were not detected in inoculated leaves of Pinot noir. Five genes, *VviLBDIa6*, *VviLBDId4*, *VviLBDIf7*, *VviLBDIIa1* and *VviLBDIIa4*, displayed contrasting infection-responsive expression profiles in Mgaloblishvili and Pinot noir (Figure 2). In susceptible Pinot noir, inoculation induced marked increases in relative expression, whereas the corresponding responses in resistant Mgaloblishvili were predominantly characterized by downregulation or comparatively modest changes. This contrast was particularly evident at 24 hpi, when *VviLBDId4*, *VviLBDIf7*, *VviLBDIIa1* and *VviLBDIIa4* reached their highest relative expression in Pinot noir, while their expression in Mgaloblishvili remained below or close to the corresponding non-inoculated controls. Peak relative expression values in Pinot noir were approximately 95 for *VviLBDId4*, 140 for *VviLBDIIa1*, 35 for *VviLBDIIa4* and 13 for *VviLBDIf7*, all significantly higher than in the untreated control. *VviLBDIa6* instead peaked at 48 hpi, reaching a relative expression value of approximately 22, also significantly higher than in the non-inoculated samples, whereas it was strongly downregulated in Mgaloblishvili at the same time point. Although induction was also observed in Mgaloblishvili, particularly for *VviLBDIa6* and *VviLBDId4*, these increases were smaller, with relative expression values reaching approximately 4 and 3, respectively. Together, the contrasting direction, magnitude, and timing of these responses supported prioritization of the five genes as putative susceptibility candidates.

**Figure 2.**
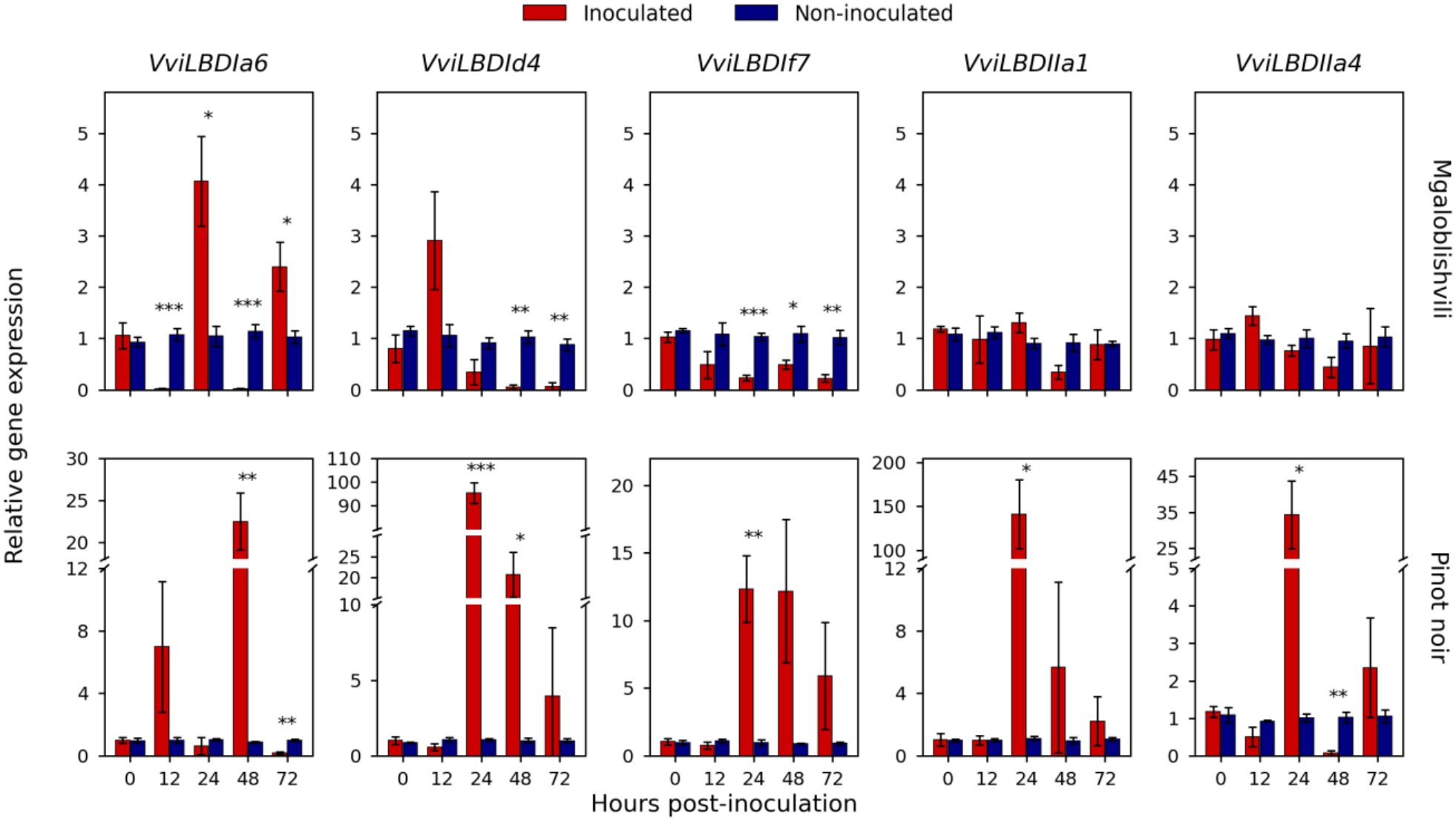
Expression of five candidate *VviLBD* susceptibility genes in response to *P. viticola* inoculation. Relative gene expression was assessed in leaves of the downy mildew-resistant cultivar Mgaloblishvili and the susceptible cultivar Pinot noir. Inoculated and non-inoculated samples were compared at 0, 12, 24, 48 and 72 hours post-inoculation (hpi). Bars represent the means of 2^−ΔΔCt^ values, and error bars indicate standard deviations. Asterisks indicate significant differences between inoculated and non-inoculated samples within each cultivar and sampling time: p < 0.05 (*), p < 0.01 (**), p < 0.001 (***).

### 3.2 Candidate susceptibility genes display distinct developmental and genotype-dependent expression patterns

To contextualize the responses of the five candidate susceptibility genes identified during *P. viticola* infection, their expression profiles were examined across buds, inflorescences, berries, leaves, roots and tendrils of Mgaloblishvili and Pinot noir. For berries, developmental and ripening stages were additionally characterized through measurements of size, weight, soluble solids and total anthocyanin content, providing a physiological context for the expression analysis (Supplementary File, section Berry phenotyping; Supplementary Figure S3; Supplementary Table S6). The candidate expression profiles were obtained as part of a broader atlas of 46 *VviLBD* genes. The complete dataset, including all other family members analyzed, is provided in Supplementary Table S7. Overall expression patterns and developmental profiles are described in the Supplementary File (section Organ- and genotype-dependent expression patterns across the *VviLBD* family), with the PCA presented in Supplementary Figure S4 and organ-specific expression in Supplementary Table S7 and Supplementary Figures S5-S9. *VviLBDIa6* showed contrasting developmental profiles between cultivars across several organs. During bud development, its relative expression decreased after E-L 1 in Mgaloblishvili but progressively increased in Pinot noir (Supplementary Figure S5). It was also detected in young and mature Pinot noir leaves but not in the corresponding Mgaloblishvili (Supplementary Figure S5). During berry development, its expression strongly increased at E-L 35 and E-L 38 in Pinot noir, whereas it remained low or undetectable at the corresponding stages in Mgaloblishvili (Supplementary Figure S5). Cultivar-dependent differences were also evident for *VviLBDIf7* and *VviLBDId4* during leaf development (Supplementary Figures S6 and S7). *VviLBDIf7* was not detected in Mgaloblishvili leaves but increased strongly during Pinot noir leaf development, reaching its highest relative expression at E-L 43 (Supplementary Figure S7). *VviLBDId4* was expressed in both cultivars, although its late-development increase was substantially greater in Pinot noir (Supplementary Figure S6). By contrast, *VviLBDIIa1* showed largely comparable developmental trends between cultivars, including decreased expression in secondary compared with primary roots (Supplementary Figure S8). *VviLBDIIa4* expression varied among organs, with neither cultivar consistently showing higher relative expression across the organs and developmental stages examined (Supplementary Figure S9). None of the five candidate susceptibility genes showed significant expression changes across the tendril developmental stages examined in either cultivar (Supplementary Figures S5-S9; Supplementary Table S7). Together, these profiles indicate that the contrasting infection responses of the five candidates occurred against distinct developmental expression profiles, rather than simply reflecting a shared pattern of higher expression in the susceptible cultivar.

### 3.3 Candidate *VviLBD* loci show localized haplotype variation

To investigate whether candidate-specific expression patterns were accompanied by haplotype- or locus-level structural variation, we compared the genomic organization of the *VviLBD* family across the haplotype-resolved genomes of Mgaloblishvili, Pinot noir and Merlot, together with the PN40024v5 T2T reference (Supplementary Figure S10). Mgaloblishvili and Pinot noir represented the resistant and susceptible backgrounds used for expression profiling, respectively. Merlot was included as an additional downy mildew-susceptible genotype to broaden the genomic comparison, and to characterize the candidate loci in the background used for subsequent dsRNA-mediated functional screening.

Gene identification and assignment in target varieties integrated PF03195 domain detection, genomic mapping of the PN40024v2 *LBD* coding sequences, and reciprocal protein-similarity analyses. The complete family catalogs and family-wide comparisons are reported in Supplementary Table S8 and S9 and in the Supplementary file (section Haplotype-resolved comparative genomics reveals localized variation within the *VviLBD* family).

The five putative candidate S-genes were recovered at the genotype level in Mgaloblishvili, Pinot noir, Merlot, and PN40024v5 and showed strong predicted protein conservation (97.7-100% identity to the corresponding PN40024v2 reference), although no *VviLBDIa6* counterpart was recovered from Pinot noir haplotype 2, and no *VviLBDIIa1* locus was found in Merlot haplotype MNC. Domain and protein-similarity evidence also supported *VviLBDIIa4* homologues not selected as genomic-mapping best targets (Figure 3; Supplementary Table S8 and S10; Supplementary Figures S11-S15). Among the candidates, *VviLBDId4* exhibited the most pronounced copy-number variation across haplotypes. While Mgaloblishvili and Merlot harbored a single supported homologue per haplotype, Pinot noir carried one haplotype-1 model and two haplotype-2 copies separated by approximately 82 kb, both encoding proteins identical to the PN40024v2 reference (Figure 3; Supplementary Tables S8 and S10).

**Figure 3.**
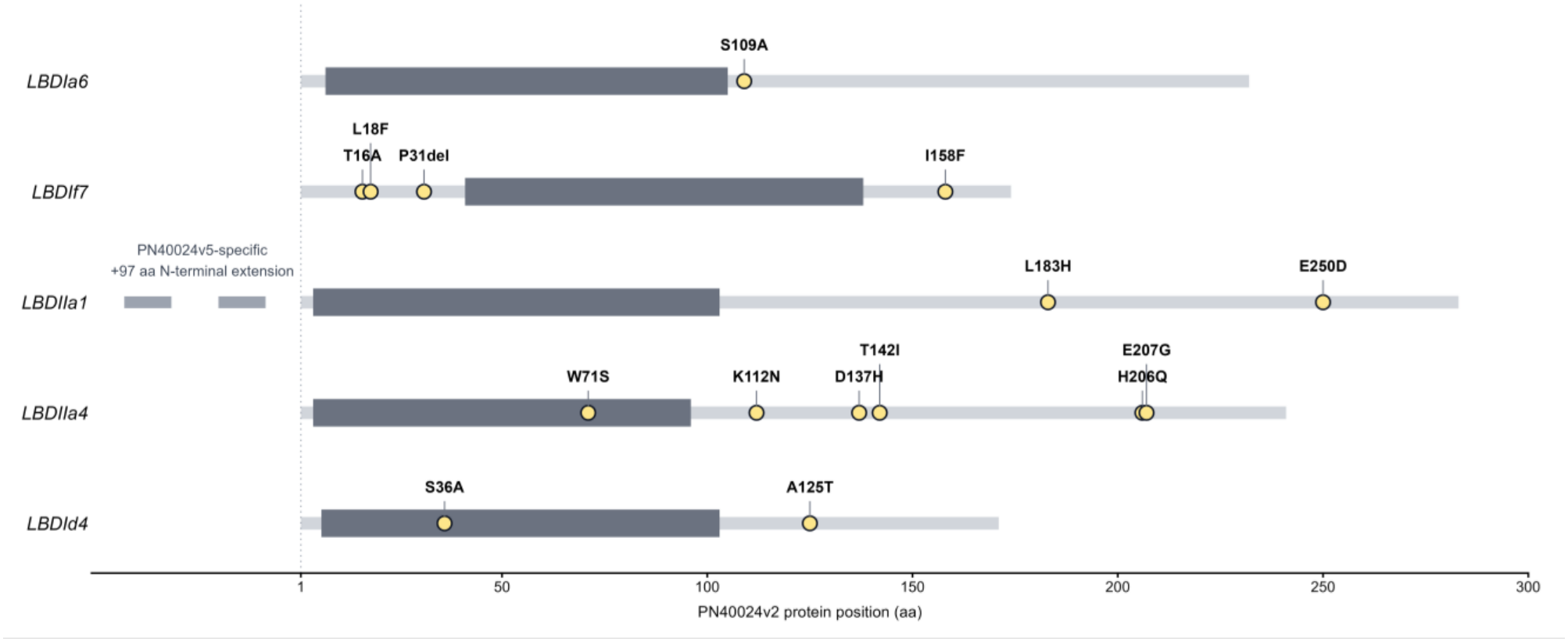
Schematic representation of candidate proteins alignment. PF03195 LOB domain is shown in dark grey. Amino acid variations are indicated by yellow dots and substitution labels. The PN40024v5-specific LBDIIa1 extension is not represented according to scale.

### 3.4 Candidate *VviLBD* proteins are broadly conserved across genotypes and haplotypes

The candidate proteins were examined within a family-wide maximum-likelihood phylogeny reconstructed from the whole dataset of LBD protein sequences (Figure 4; Supplementary Table S11). The detailed phylogenetic results for the entire family are reported in the Supplementary file (section Comparative phylogenetic analysis supports broad conservation of the *VviLBD* family). The five candidate susceptibility genes were distributed among four LBD subclasses: *VviLBDIa6*, *VviLBDId4* and *VviLBDIf7* belonged to subclasses Ia, Id and If, respectively, whereas *VviLBDIIa1* and *VviLBDIIa4* belonged to subclass IIa. They therefore occupied distinct regions of the tree rather than forming a single clade. In the phylogenetic tree, the sequences assigned to each candidate generally grouped with the corresponding PN40024v2 reference, showing comparable locus-associated clustering in different genetic backgrounds (Supplementary Figure S10; Supplementary Table S11). In particular, *VviLBDIa6* and *VviLBDId4* retained distinct clades, as in the case of the reference, while *VviLBDIIa1* and *VviLBDIIa4* occupied neighboring but distinguishable clades within the Class II portion of the tree. *VviLBDIf7* was located within the broader If clade, where relationships among closely related chromosome 13 paralogues were less clearly resolved. Consequently, candidate clustering was predominantly associated with locus identity, without an evident separation according to cultivar susceptibility phenotype.

**Figure 4.**
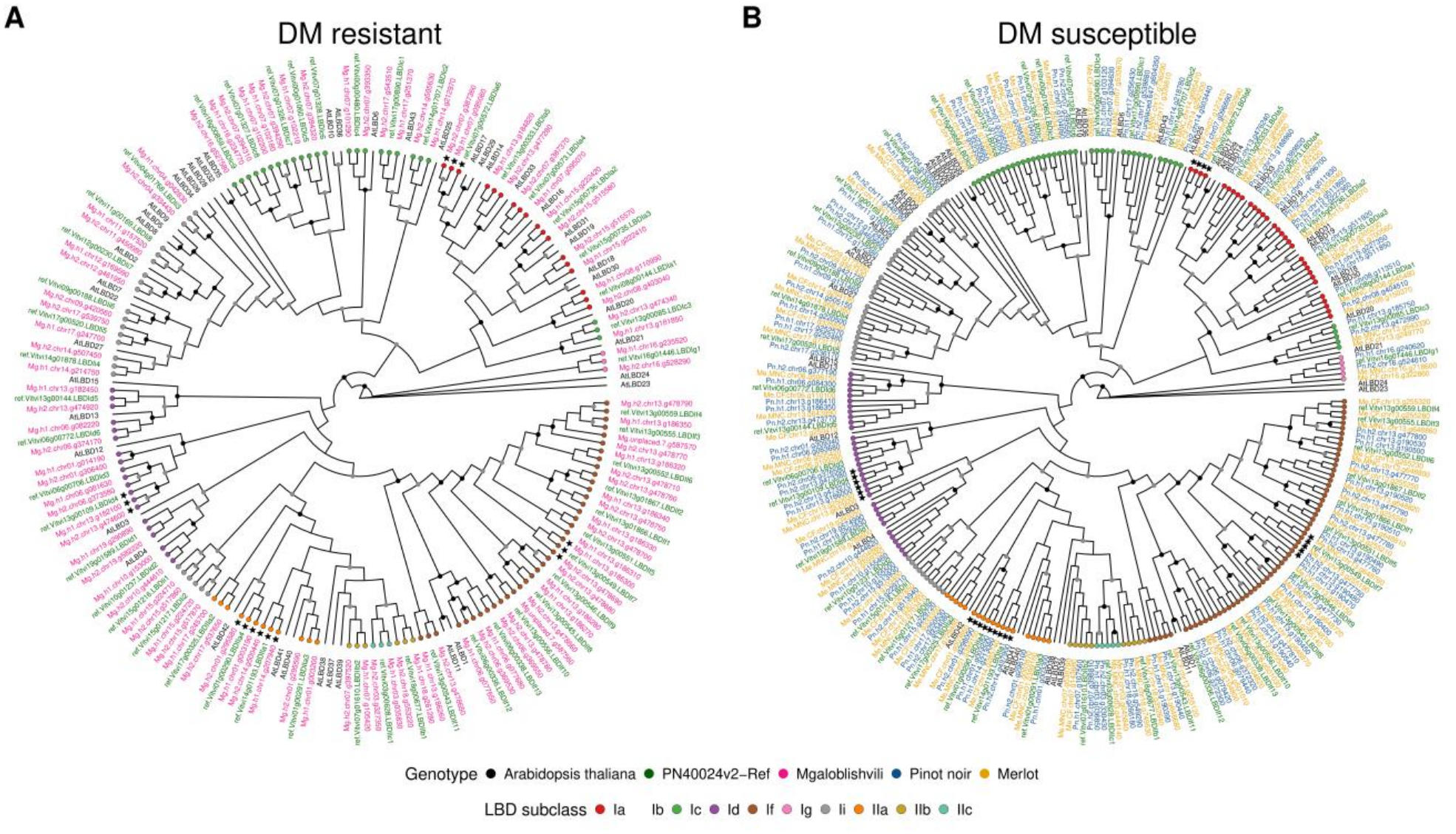
Phylogenetic relationships among LBD proteins of *Vitis vinifera* genotypes with contrasting susceptibility to downy mildew (DM). Maximum-likelihood phylogenetic analysis was performed on the complete dataset of LBD protein sequences using IQ-TREE, with the Q.PLANT+I+R4 amino-acid substitution model selected by ModelFinder Plus. Prior to tree inference, the multiple sequence alignment was trimmed by retaining positions represented in at least 95% of the sequences. The two panels represent pruned views of the same maximum-likelihood tree. **(A)** Phylogenetic tree of PN40024v2 (grapevine original reference), *Arabidopsis thaliana*, and the downy mildew resistant genotype Mgaloblishvili. **(B)** Phylogenetic tree of PN40024v2, *A. thaliana*, and the downy mildew-susceptible cultivars Pinot noir and Merlot. Tip-label colors indicate *V. vinifera variety*, whereas filled circles indicate LBD subclasses assigned according to phylogenetic clustering with the PN40024v2 reference LBD proteins. Black stars identify the candidate genes selected according to gene expression data (*LBDIa6*, *LBDIf7*, *LBDIIa1*, *LBDIIa4*, and *LBDId4*). Black circles at internal nodes indicate strong branch support, defined as SH-aLRT ≥80% and ultrafast bootstrap (UFBoot) ≥95%, based on 1,000 replicates for each test. Gray dots at internal nodes indicate supported branches with ultrafast bootstrap (UFBoot) ≥70%. Trees are displayed as circular cladograms; branch lengths are not proportional to evolutionary distance.

Full-length protein alignments of the five prioritized *VviLBD* candidate genes revealed a high degree of sequence conservation across genotypes and haplotypes, with only a limited number of amino-acid substitutions and a single deletion event (Figure 3; Supplementary Figures S11-S15; Supplementary Table S10). The distribution of variable sites differed among candidates. *VviLBDIa6* displayed a single substitution (S109A), whereas *VviLBDIf7* exhibited three substitutions (T16A, L18F and I158F) and a deletion at position 31 (P31del), all outside the PF03195-aligned LOB domain. Similarly, the two substitutions in *VviLBDIIa1* (L183H and E250D) were located downstream of this domain. *VviLBDIIa4* showed the largest number of variable sites, with six substitutions, including W71S within the LOB domain and five additional substitutions outside it. *VviLBDId4* displayed two substitutions, S36A within the domain and A125T downstream of it. Furthermore, a 97-amino-acid N-terminal extension was detected only in the PN40024v5 *VviLBDIIa1* sequence (Figure 3). Overall, most sequence variation occurred outside the PF03195-aligned LOB domain, indicating strong conservation of the characteristic N-terminal DNA-binding region (Figure 3; Supplementary Figures S10-S14; Supplementary Table S10).

### 3.5 Promoter variation reveals haplotype-specific cis-regulatory diversification among *VviLBD* candidate S-genes

Since candidate proteins remained highly conserved despite a significant transcriptional divergence, variation in their proximal regulatory regions was also analyzed. Comparative analysis of the 2-kb upstream regions of the selected candidate S-genes revealed haplotype-specific variation in predicted cis-regulatory architecture. At significance threshold of P < 1 × 10⁻⁵, 5,071 motif occurrences were consolidated into 701 homologous TFBS clusters, of which 116 were differential between genotypes; after applying q ≤ 0.05, intergenic-location and alignment-quality criteria, 32 high-confidence differential clusters were retained and consolidated into eight cis-regulatory hotspots (Supplementary Figure S16; Supplementary Table S12).

*VviLBDIa6* presented two high-confidence hotspots involving BPC/C2H2/ERF-DREB- and DOF/MADS-compatible motifs, with configurations varying among haplotypes rather than separating resistant and susceptible cultivars. *VviLBDIIa4* showed a single TCP-compatible differential hotspot. On the contrary, no high-confidence differential hotspot was recovered for *VviLBDIf7* or *VviLBDIIa1.* Moreover, the latter could not be compared in Merlot haplotype MNC because an orthologous locus was not recovered by previous analyses (Supplementary Figure S16; Supplementary Table S12).

The strongest cis-regulatory diversification occurred at *VviLBDId4*, with 13 high-confidence differential TFBS clusters grouped into five hotspots involving *ERF/DREB*-, *CPP*- and *DOF*-compatible motifs. Interestingly, Mgaloblishvili and Merlot showed closely similar promoter haplotypes, including complete identity between Mgaloblishvili haplotype 1 and Merlot haplotype CF across the 2-kb sequence; while both Pinot noir haplotype 2 copies and PN40024v5 displayed a distinct configuration with additional copy-specific variation (Supplementary Figure S16; Supplementary Table S12).

Overall, cis-regulatory variation was predominantly haplotype-specific rather than partitioned according to cultivar response to *P. viticola* (Supplementary Figure S16; Supplementary Table S12).

### 3.6 Co-expression networks link candidate *VviLBD* susceptibility genes to defense-related processes and cell-wall remodeling

Gene-centered co-expression networks of the five potential candidate S-genes were analyzed using the PN40024v5 T2T leaf aggregated GCN database to explore their functional associations (Supplementary Table S13). The strongest association with defense-related processes was observed for *VviLBDIf7*. Its co-expression network was highly enriched in jasmonic acid-related functions (adjusted *P* = 1.0 × 10⁻¹⁶), including *JAZ* transcriptional co-regulators and jasmonate biosynthesis, as well as genes involved in wound responses, terpenoid metabolism and systemic acquired resistance. Consistently, highly ranked co-expressed genes included *JAZ2*, *JAZ5*, *ERF9*, *ERF126*, *FAD7,* and several terpene synthases. *VviLBDId4* showed a partially overlapping defense-associated network, enriched in secondary metabolism, jasmonic acid-related processes, wound responses, phenolic/flavonoid metabolism, pathogen-defense mechanisms, and systemic acquired resistance. Notably, its highly ranked targets included the stilbene regulator *MYB14*, *JAZ2*, several *WRKY* and *ERF* transcription factors, lipoxygenase and terpene-biosynthesis genes, as well as *DMR6-1*. The *VviLBDIIa1* network was characterized by numerous highly co-expressed wound-induced genes and showed enrichment for ethylene signaling and regulation of jasmonic acid-mediated signaling. *VviLBDIIa4* was predominantly associated with cell-wall organization and remodeling, particularly pectin modification and degradation, together with jasmonate biosynthesis. Its network also included pathogenesis-related and *WRKY* genes (Supplementary Table S13). As *VviLBDIa6* was not represented in the leaf aggregated GCN database, its co-expression context was not explored (Supplementary Table S13).

### 3.7 dsRNA treatment reduces *P. viticola* sporulation on treated leaf discs

Among the five candidates, *VviLBDId4* and *VviLBDIIa4* were selected for dsRNA-mediated functional screening based on their contrasting expression responses to *P. viticola* in Mgaloblishvili and Pinot noir, and their co-expression associations with defense-related processes and cell-wall remodeling, respectively. *VviLBDIf7* had already been functionally investigated through dsRNA-mediated silencing in Pinot noir (Marcianò *et al*., 2021). The selected candidates were subsequently subjected to functional screening in Merlot, included as an additional susceptible background. Prior to that, the susceptibility-associated expression patterns of the selected *VviLBD* candidates were assessed in Merlot, confirming their early up-regulation following *P. viticola* inoculation (Supplementary File, Results section Susceptibility-associated up-regulation of candidate S-genes in Merlot; Supplementary Table S14).

Sequence comparisons confirmed high conservation of the selected targets between Pinot noir and Merlot, supporting the design of dsRNAs targeting *VviLBDId4* and *VviLBDIIa4* (413 and 422 bp, respectively). *In silico* specificity analysis predicted four potential off-target transcripts for the *VviLBDId4* dsRNA, with fewer siRNA hits than for the intended target, whereas no off-target transcripts were predicted for the *VviLBDIIa4* dsRNA. Details of sequence comparisons, dsRNA synthesis and off-target predictions are provided in the Supplementary File (sections *VviLBDId4* and *VviLBDIIa4* sequence is conserved between cultivars, and section *In silico* analysis predicts potential off-targets for *VviLBDId4* dsRNA), Supplementary Tables S15 and S16, and Supplementary Figure S17.

Merlot leaf discs were treated with VviLBDId4_dsRNA and VviLBDIIa4_dsRNA, and target gene knockdown was evaluated at 3 and 5 days after treatment (DAT). A statistically significant reduction in *VviLBDId4* and *VviLBDIIa4* expression was observed at 3 DAT in VviLBDId4_dsRNA- and VviLBDIIa4_dsRNA-treated leaves compared with water-treated controls (Figure 5). At 5 DAT, no significant differences were detected between treated and untreated samples. To assess whether dsRNA treatment affected downy mildew disease development, dsRNA- and water-treated leaf discs were inoculated with *P. viticola*, and disease severity was estimated by measuring the percentage of sporulating area (PSA). In leaves sampled at 3 DAT, no statistically significant differences in PSA values were observed between dsRNA-treated and water-treated samples (Figure 5). However, in leaves sampled at 5 DAT, PSA values in water-treated leaves were approximately 2.5-fold higher than those recorded in VviLBDId4_dsRNA-treated leaves and 1.5-fold higher than VviLBDIIa4_dsRNA-treated discs.

**Figure 5.**
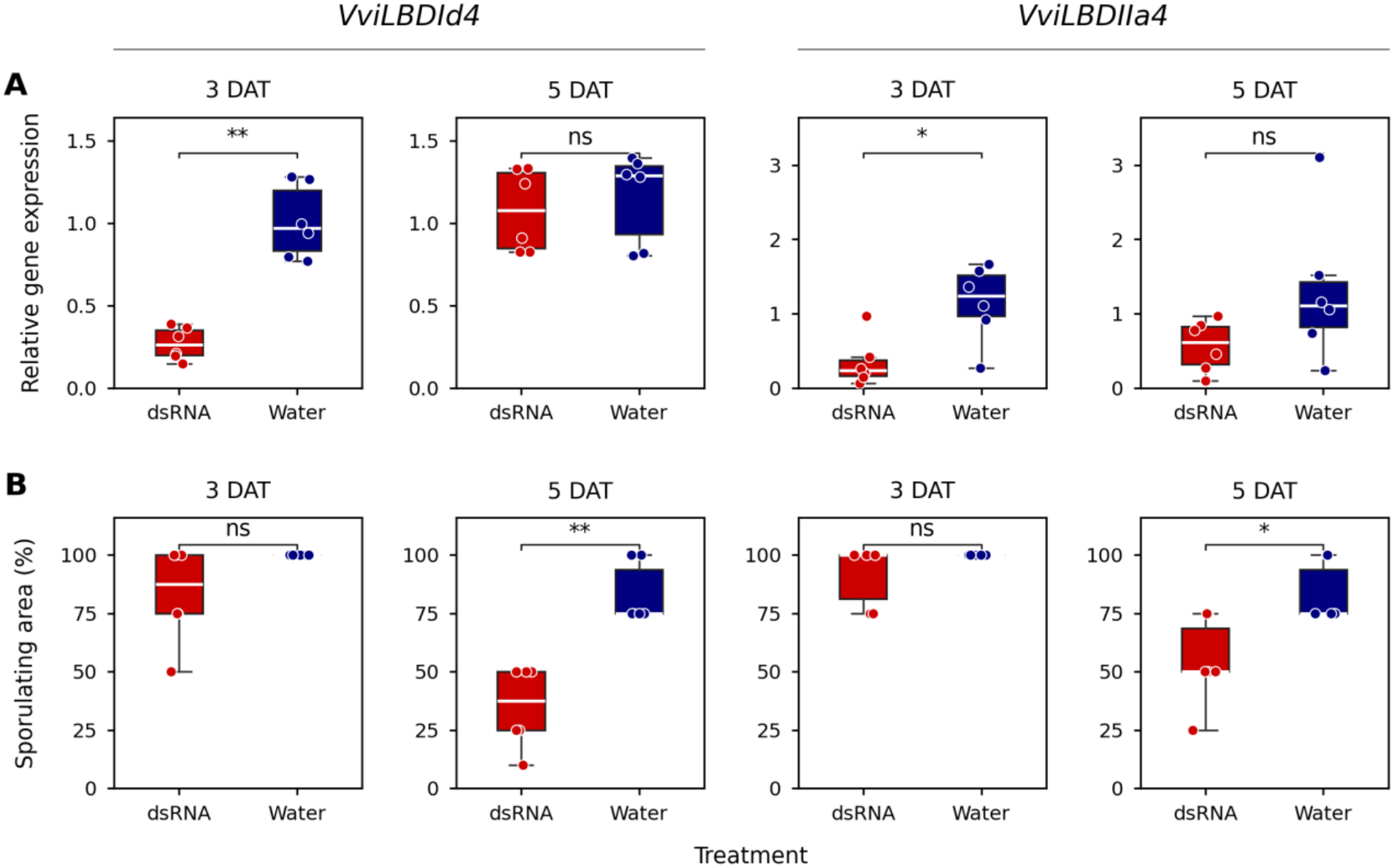
Effect of dsRNA treatments on target gene expression and *P. viticola* sporulation in Merlot leaf discs. Relative expression of the target genes **(A)**, and sporulating area (PSA) % **(B),** were assessed at 3 and 5 days after treatment (DAT). Results are shown for *VviLBDId4* (left) and *VviLBDIIa4* (right), comparing gene-specific dsRNA-treated disc samples with water-treated controls. Points represent individual observations (n = 6 per treatment and time point). Boxes indicate the interquartile range, horizontal lines represent medians, and whiskers extend to the most extreme values within 1.5 times the interquartile range. Brackets indicate pairwise comparisons using the Wilcoxon rank-sum test, according to the normality assessment. Significance levels: p < 0.05 (*), p < 0.01 (**), ns = not significant.

## 4. Discussion

### 4.1 Candidate susceptibility genes exhibit distinct infection-responsive and developmental regulation

Evidence that infection-responsive *LBD* transcription factors can contribute to disease susceptibility, as demonstrated for *AtLBD20* and *CsLOB1* (Thatcher *et al*., 2012; Zou *et al*., 2021), provides a rationale for investigating their contrasting regulation in resistant and susceptible grapevine genotypes. Under our experimental conditions, the lower disease severity in Mgaloblishvili than in Pinot noir confirmed their contrasting susceptibility to *P. viticola*, consistent with previous findings (Toffolatti *et al*., 2018). Against this phenotypic background, *VviLBDIa6*, *VviLBDId4*, *VviLBDIf7*, *VviLBDIIa1* and *VviLBDIIa4* showed pronounced induction in inoculated Pinot noir leaves, whereas weaker induction or downregulation was observed in Mgaloblishvili, providing the basis for prioritizing them as candidate susceptibility factors. The identification of *VviLBDIf7*, whose involvement in susceptibility had previously been supported by dsRNA-mediated silencing (Marcianò *et al*., 2021), connects the present screening with earlier functional evidence.

The timing of these responses is relevant to the establishment of a biotrophic interaction. In susceptible grapevine, stomatal penetration and substomatal vesicle formation are followed by the establishment of the first haustorial contact within 24 hpi, additional haustoria along the primary hypha by 48 hpi and further intercellular mycelial extension at 72 hpi (Yin *et al*., 2017; Toffolatti *et al*., 2018). Host responses begin earlier, with apoplastic changes associated with recognition, reactive oxygen species signaling and cell-wall modification detected in a tolerant genotype at 6 h after contact (Figueiredo *et al*., 2023). Early transcriptional reprogramming has also been associated with tolerance, whereas stronger modulation of signaling and metabolic processes became apparent at 24 hpi in susceptible plants (Azevedo *et al*., 2022). Within this temporal framework, *VviLBDId4*, *VviLBDIIa1* and *VviLBDIIa4* displayed marked responses at 24 hpi followed by different degrees of decline, while *VviLBDIf7* maintained similar induction at 24 and 48 hpi and *VviLBDIa6* showed elevated expression at 12 and 48 hpi. These overlapping but distinct trajectories suggest potential involvement in several host processes operating during the establishment and progression of compatibility.

Such processes should be considered in light of the established roles of LBDs in organ development (Xu et al., 2016), cambial activity and vascular differentiation in woody plants (Han *et al*., 2021), and their tissue-specific expression in grapevine (Grimplet *et al*., 2017). Our expression atlas identified 21 genes detected throughout the analyzed organs and conditions in both cultivars, alongside members with more restricted expression profiles. Buds contained a particularly broad detectable repertoire, while expression changes between primary and secondary roots and across inflorescence and berry stages were consistent with previous evidence of *LBD* involvement in root development (Goh *et al*., 2019) and tissue-specific expression in grapevine (Grimplet *et al*., 2017). These patterns provide physiological context without establishing individual gene functions. Interestingly, pathogen responsiveness in *VviLBDIa6*, *VviLBDIf7* and *VviLBDId4* accompanied broader differences in organ-specific expression between cultivars, whereas the divergence of *VviLBDIIa1* and, to a lesser extent, *VviLBDIIa4* appeared more closely associated with infection. Lastly, *VviLBDIa6* was a perfect illustration of how contrasting infection responses may occur within a broader context of genotype-dependent developmental expression.

Together, the temporal and developmental expression profiles suggest that the candidates may link infection responses to distinct host physiological programs. Establishing whether, when and in which tissues each candidate contributes to susceptibility will therefore be essential for determining whether disease-related effects can be separated from their broader physiological and developmental functions.

### 4.2 Genomic and promoter variation provides locus-specific regulatory context for candidates

Despite widespread structural and copy-number variation affecting stress- and resistance-related genes in grapevine (Long *et al*., 2024), the *VviLBD* repertoire was comparatively conserved across Mgaloblishvili, Pinot noir and Merlot. The additional closely related *VviLBDId4* copy recovered on Pinot noir haplotype 2 illustrates local diversification within a conserved transcription-factor family, potentially enabling specialization through regulatory divergence, subfunctionalization or neofunctionalization (Chanderbali et al., 2015; Romani and Moreno, 2021), although its expression and function remain unresolved.

The promoter analysis revealed substantial differences among candidates in the extent of predicted cis-regulatory variation. *VviLBDId4* presented five high-confidence differential hotspots involving ERF/DREB-, CPP- and DOF-compatible motifs, distinguishing the two Pinot noir haplotype 2 copies and PN40024 from Mgaloblishvili, Merlot and Pinot noir haplotype 1. It is well known that promoter variation can influence defense inducibility, as demonstrated for grapevine *MYB14* alleles (Duan *et al*., 2016). However, these promoters’ configurations did not segregate with disease phenotype: the recovered upstream sequences of Mgaloblishvili haplotype 1 and Merlot haplotype CF were identical, and their second haplotypes were highly similar. Nevertheless, reduced sporulation accompanying *VviLBDId4* suppression in Merlot supports its potential contribution to susceptibility in a different local regulatory context from Pinot noir, whose distinctive configuration remains to be functionally characterized.

*VviLBDIa6* and *VviLBDIIa4* presented two heterogeneous regions (ERF/DREB-, DOF- and MADS-compatible motifs) and one TCP-compatible hotspot, respectively, with configurations crossing resistant and susceptible backgrounds. Conversely, *VviLBDIf7* and *VviLBDIIa1* showed contrasting infection responses without high-confidence differential hotspots in the upstream regions examined. Consequently, the detected promoter variation cannot account for all expression differences, and additional cis-regulatory effects, regulation in trans and chromatin-state differences remain possible. Finally, adding another interesting layer, *P. viticola* effectors are known to alter host transcription factor activity. In literature, effector PvRXLR13 is reported to be able to attenuate *VviHY5* DNA-binding activity, whereas PvRXLR111 can stabilize the negative immune regulator *VviWRKY40* (Ma *et al*., 2021; Liu *et al*., 2025). The conserved HY5-compatible sites upstream of *VviLBDIIa1* and WRKY-compatible site upstream of *VviLBDId4* suggest potential connections to these pathways, although binding by these transcription factors and its consequences for candidate expression remain to be tested.

### 4.3 Co-expression networks and preliminary functional screening suggest complementary physiological routes to susceptibility

Although the co-expression networks here described were derived from the reference PN40024v5 T2T Leaf Agg GCN dataset and were not infection-specific, they provided insights into the physiological processes through which the candidates may influence the interaction.

The association of *VviLBDId4, VviLBDIf7* and *VviLBDIIa1* with jasmonate- and wound-responsive regulators suggests potential modulation of hormone-dependent outputs, whose contribution to the grapevine-*P. viticola* interaction depends on timing and physiological context (Guerreiro *et al*., 2016). A functional precedent is provided by *Arabidopsis thaliana LBD20*, whose loss increases resistance to *F. oxysporum* while altering selected jasmonate-regulated responses (Thatcher *et al*., 2012). Moreover, the response of *VviLBDIIa1* to *Botrytis cinerea* further supports recruitment beyond the present pathosystem (Grimplet *et al*., 2017).

Connections with specialized metabolism and salicylate homeostasis suggest that these candidates may influence the coordination of antimicrobial responses and immune regulation. This possibility is particularly relevant in the case of *VviLBDId4*, whose network includes both *MYB14*, a jasmonate-responsive regulator associated with defense-related stilbene accumulation (Duan *et al*., 2016), and *VviDMR6*, whose disruption reduces downy mildew susceptibility and increases salicylic acid accumulation (Djennane *et al*., 2024). Associations with *VviDLO1* in the *VviLBDId4* and *VviLBDIIa1* networks reinforce this hypothesis, while leaving the direction and physiological consequences of regulation unresolved.

For *VviLBDIIa4*, associations with pectin-modifying genes (*PME10* and *PME12*) and sugar-related genes (*VINV1* and *HT5*) suggest a complementary connection with wall properties and carbohydrate allocation. A connection that is also supported by *VviLBDIIa1* association with *PME11*. These processes could influence both haustorial accommodation and immunity, because wall modification can affect physical properties and damage-associated signaling in the patho-system (Bacete *et al*., 2018). In fact, early wall-related changes in the grapevine apoplast following *P. viticola* contact seem to support the relevance of this hypothesis (Figueiredo *et al*., 2023), although candidate-dependent effects on wall integrity and sugar availability remain to be demonstrated.

Previous studies of Mgaloblishvili emphasize why these pathways cannot be assigned exclusively to susceptibility. In the cultivar, resistance involves ethylene-related signaling, antimicrobial metabolism and structural responses, without necessarily requiring stronger induction of specific metabolite genes, such as stilbene biosynthesis genes (Toffolatti *et al*., 2018). Likewise, the proposed contributions of susceptibility-factor variation at *Rpv29* and defense-associated regulation at *Rpv31* highlight complementary routes to resistance in the variety (Ricciardi *et al*., 2025). Consequently, the relevant distinction between resistant and susceptible phenotypes may therefore lie in which components are recruited, when they act, and how their activities are coordinated. In this context, these new findings support a working model in which infection-responsive *VviLBDs* participate in the reorganization of hormonal, metabolic and structural host processes during a compatible interaction (Figure 6).

**Figure 6.**
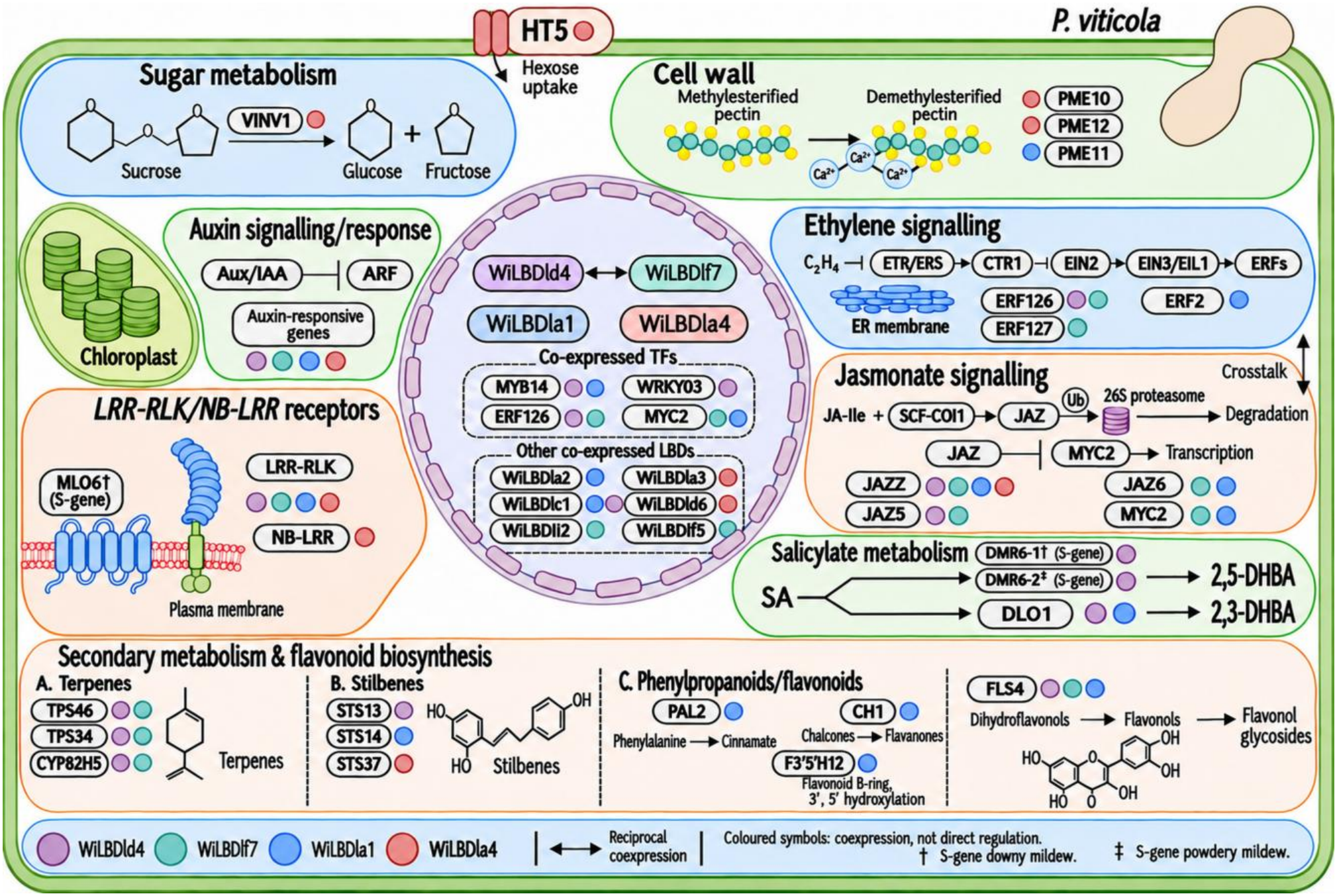
Functional overview of co-expression networks associated with candidate *VviLBD* susceptibility genes. Selected associations from Supplementary Table S13 are organized into functional modules within a schematic grapevine cell. Colored circles indicate co-expression with *VviLBDId4* (purple), *VviLBDIf7* (green), *VviLBDIIa1* (blue), *VviLBDIIa4* (red). Multiple circles denote shared associations. The bidirectional arrow indicates reciprocal co-expression between *VviLBDId4* and *VviLBDIf7*. Networks derive from the PN40024v5 T2T Leaf Agg GCN database. Symbols mark susceptibility-related genes for downy mildew (✝) and powdery mildew (‡). Solid arrows and inhibitory bars depict functional relationships for context. Co-expression does not imply direct *LBD*-mediated regulation. Cellular placement and chemical structures are schematic. AI generated.

Building on previous work establishing the feasibility of exogenous dsRNA-mediated silencing of *VviLBDIf7* and assessing potential off-target effects (Marcianò *et al*., 2021), the present screening showed that transient suppression of *VviLBDId4* and *VviLBDIIa4* in susceptible Merlot was accompanied by reduced *P. viticola* sporulation, with a more pronounced reduction following treatment targeting *VviLBDId4*. These observations provide further functional evidence consistent with the hypothesized involvement of both genes in susceptibility. Although inclusion of a non-targeting dsRNA control will be necessary to further substantiate the specificity of the observed effects, these findings provide a basis for exploring RNAi- and genome editing-based strategies for downy mildew management while preserving essential plant developmental traits.

## Supplementary data Supplementary File

Supplementary Materials and Methods S1 (S1.1-S1.8) Supplementary Results S2 (S2.1-S2.8) Supplementary Figures S1-S17

Supplementary Tables list S1-S16

## Supplementary Figures S1-S17

**Supplementary Figure S1.** Principal component analysis (PCA) of the expression profiles of 46 *VviLBD* genes in leaves of Mgaloblishvili and Pinot noir experimentally inoculated with *P. viticola*.

**Supplementary Figure S2.** Phenotypical variation of Mgaloblishvili and Pinot noir berries collected at four developmental stages (E-L 29, 32, 35 and 38).

**Supplementary Figure S3.** PCA of the expression profiles of 46 *VviLBD* genes across organs and developmental stages in the downy mildew-resistant grapevine cultivar Mgaloblishvili and the susceptible cultivar Pinot noir.

**Supplementary Figure S4.** Developmental expression patterns of *VviLBDIa6* across grapevine organs. Heatmaps illustrating the relative expression of *VviLBDIa6* in different organs of *Vitis vinifera* cv. Mgaloblishvili (Mg) and cv. Pinot noir (Pn) at the sampled developmental stages.

**Supplementary Figure S5.** Developmental expression patterns of *VviLBDId4* across grapevine organs. Heatmaps illustrating the relative expression of *VviLBDId4* in different organs of *Vitis vinifera* cv. Mgaloblishvili (Mg) and cv. Pinot noir (Pn) at the sampled developmental stages.

**Supplementary Figure S6.** Developmental expression patterns of *VviLBDIf7* across grapevine organs. Heatmaps illustrating the relative expression of *VviLBDIf7* in different organs of *Vitis vinifera* cv. Mgaloblishvili (Mg) and cv. Pinot noir (Pn) at the sampled developmental stages.

**Supplementary Figure S7.** Developmental expression patterns of *VviLBDIIa1* across grapevine organs. Heatmaps illustrating the relative expression of *VviLBDIIa1* in different organs of *Vitis vinifera* cv. Mgaloblishvili (Mg) and cv. Pinot noir (Pn) at the sampled developmental stages.

**Supplementary Figure S8.** Developmental expression patterns of *VviLBDIIa4* across grapevine organs. Heatmaps illustrating the relative expression of *VviLBDIIa4* in different organs of *Vitis vinifera* cv. Mgaloblishvili (Mg) and cv. Pinot noir (Pn) at the sampled developmental stages.

**Supplementary Figure S9:** Genomic distribution and haplotype-variable *LBD* loci across grapevine reference genome and varieties.

**Supplementary Figure S10.** Comparative amino acid sequence alignments of candidate S gene *VviLBDIa6*.

**Supplementary Figure S11.** Comparative amino acid sequence alignments of candidate S gene *VviLBDId4*.

**Supplementary Figure S12.** Comparative amino acid sequence alignments of candidate S gene *VviLBDIf7*.

**Supplementary Figure S13.** Comparative amino acid sequence alignments of candidate S gene *VviLBDIIa1*.

**Supplementary Figure S14.** Comparative amino acid sequence alignments of candidate S gene *VviLBDIIa4*.

**Supplementary Figure S15.** Haplotype-specific variation in predicted cis-regulatory elements of *VviLBD* susceptibility-related candidates.

**Supplementary Figure S16.** siFi21 analysis plots obtained using the selected template for *VviLBDId4*_dsRNA (panel A) and *VviLBDIIa4*_dsRNA (panel B) in the *Vitis vinifera* cv. Merlot cl. 343 genome.

**Supplementary Figure S17.** Organs (buds, inflorescences, grapes, leaves, roots and tendrils) and developmental stages sampled for the *VviLBD* gene expression atlas in the grapevine cultivars Mgaloblishvili and Pinot noir.

## Supplementary Tables S1-S16

**Supplementary Table S1.** Targeted expression profiles of *VviLBD* genes across *Plasmopara viticola* infection.

**Supplementary Table S2.** Berry phenotyping of Mgaloblishvili and Pinot noir, including longitudinal and latitudinal diameter, berry weight, soluble-solids content (°Brix) and total anthocyanin content at the investigated reproductive stages.

**Supplementary Table S3.** Targeted expression profiles of *VviLBD* genes across grapevine organs and developmental stages in Mgaloblishvili (Mg) and Pinot noir (Pn).

**Supplementary Table S4.** Integrated genomic identification and validation of the *VviLBD* gene family across haplotype-resolved grapevine genomes.

**Supplementary Table S5.** Haplotype-resolved genomic locations and integrated locus assignments of *VviLBD* genes across grapevine varieties.

**Supplementary Table S6.** Full-length protein-sequence variation among the five prioritized *VviLBD* candidate susceptibility genes.

**Supplementary Table S7.** Phylogenetic assignment and evaluation of class and subclass topology within the *VviLBD* protein family.

**Supplementary Table S8.** Haplotype-aware comparison of proximal promoter variation and predicted transcription-factor binding sites in *VviLBD* putative candidate susceptibility genes.

**Supplementary Table S9.** Gene-centered co-expression networks and functional enrichment analyses of the five *VviLBD* candidate susceptibility genes.

**Supplementary Table S10.** Relative expression of *VviLBDId4* and *VviLBDIIa4* in non-inoculated and *P. viticola*-inoculated leaves of Merlot, at 24, 48 and 72 hours post-inoculation.

**Supplementary Table S11.** Merlot *VviLBDId4* and *VviLBDIIa4* sequences.

**Supplementary Table S12.** dsRNA sequences. Sequence of VviLBDId4_dsRNA and VviLBDIIa4_dsRNA used to perform transient RNAi-based knockdown of selected putative candidates S-genes.

**Supplementary Table S13.** Experimental time points and sampling dates for gene expression profiling during *Plasmopara viticola* infection and across organs and developmental stages in the downy mildew-resistant grapevine cultivar Mgaloblishvili and the susceptible cultivar Pinot noir.

**Supplementary Table S14.** In silico specificity assessment of TaqMan™ assays used for targeted *VviLBD* expression profiling.

**Supplementary Table S15.** Alignment of candidate S genes *VviLBDId4* in-silico amplicon to putative expected off-target according to genes sequence similarity and TAQPIPE™ tool (Thermo Fisher Scientific).

**Supplementary Table S16.** dsRNA primers list.

## Author Contribution

GDL, VR, SLT, and OF conceived and designed the experiments. VR, ES, LB, GM, GP, GB, and BL performed the experiments, collected, and analyzed data. All authors contributed to the interpretation and discussion of the results. VR, ES, GM, and GDL wrote the manuscript. All authors reviewed and edited the manuscript and approved the final version.

## Acknowledgements

The authors thank the Agriculture, Environment and Bioenergy Doctorate program of the University of Milan, and Dr. Laura Montanini from Thermo Fisher Scientific for TaqMan assay support.

## Data availability

No new high-throughput sequencing datasets were generated in this study. Publicly available genome data were used as described in the Materials and Methods section and can be found at grapegenomics.com. Gene-centered co-expression networks data used in this work can be found at plantaeviz.tomsbiolab.com. The processed data supporting the findings of this study, including sequence alignments, phylogenetic datasets, and gene expression matrices, are available in the Supplementary Materials.

## AI statement

During the preparation of this manuscript, the authors used ChatGPT (OpenAI, latest model used: GPT-6.2) to assist with text editing, the development and refinement of some scripts for bioinformatic analyses and data visualization, and the generation of schematic illustrations. All AI-assisted outputs were critically reviewed and verified by the authors, who take full responsibility for the scientific accuracy, integrity, and originality of the work.

## References

1. Azevedo V, Daddiego L, Cardone MF, et al. 2022. Transcriptomic and methylation analysis of susceptible and tolerant grapevine genotypes following Plasmopara viticola infection. Physiologia Plantarum 174.

2. Bacete L, Mélida H, Miedes E, Molina A. 2018. Plant cell wall-mediated immunity: cell wall changes trigger disease resistance responses. Plant Journal 93, 614–636.

3. Camacho C, Coulouris G, Avagyan V, Ma N, Papadopoulos J, Bealer K, Madden TL. 2009. BLAST+: Architecture and applications. BMC Bioinformatics 10.

4. Capella-Gutiérrez S, Silla-Martínez JM, Gabaldón T. 2009. trimAl: A tool for automated alignment trimming in large-scale phylogenetic analyses. Bioinformatics 25, 1972–1973.

5. Chanderbali AS, He F, Soltis PS, Soltis DE. 2015. Out of the water: Origin and diversification of the LBD gene family. Molecular Biology and Evolution 32, 1996–2000.

6. Djennane S, Gersch S, Le-Bohec F, Piron MC, Baltenweck R, Lemaire O, Merdinoglu D, Hugueney P, Nogué F, Mestre P. 2024. CRISPR/Cas9 editing of Downy mildew resistant 6 (DMR6-1) in grapevine leads to reduced susceptibility to Plasmopara viticola. Journal of Experimental Botany 75, 2100–2112.

7. Dong Y, Duan S, Xia Q, et al. 2023. Dual domestications and origins of traits in grapevine evolution. Science 8, 892–901.

8. Duan D, Fischer S, Merz P, Bogs J, Riemann M, Nick P. 2016. An ancestral allele of grapevine transcription factor MYB14 promotes plant defence. Journal of Experimental Botany 67, 1795–1804.

9. Feng X, Xiong J, Zhang W, et al. 2022. ZmLBD5, a class-II LBD gene, negatively regulates drought tolerance by impairing abscisic acid synthesis. Plant Journal 112, 1364–1376.

10. Figueiredo J, Santos RB, Guerra-Guimarães L, Leclercq CC, Renaut J, Sousa L, Figueiredo A. 2023. Deep into the Apoplast: Grapevine and Plasmopara viticola Proteomes Reveal the Secret Beneath Host and Pathogen Communication at 6 h After Contact. Phytopathology 113, 893–903.

11. Fujita A, Soma N, Goto-Yamamoto N, Mizuno A, Kiso K, Hashizume K. 2007. Effect of Shading on Proanthocyanidin Biosynthesis in the Grape Berry.

12. Goh T, Toyokura K, Yamaguchi N, et al. 2019. Lateral root initiation requires the sequential induction of transcription factors LBD16 and PUCHI in Arabidopsis thaliana. New Phytologist 224, 749–760.

13. Grant CE, Bailey TL, Noble WS. 2011. FIMO: Scanning for occurrences of a given motif. Bioinformatics 27, 1017–1018.

14. Grimplet J, Pimentel D, Agudelo-Romero P, Martinez-Zapater JM, Fortes AM. 2017. The LATERAL ORGAN BOUNDARIES Domain gene family in grapevine: Genome-wide characterization and expression analyses during developmental processes and stress responses. Scientific Reports 7.

15. Guerreiro A, Figueiredo J, Sousa Silva M, Figueiredo A. 2016. Linking jasmonic acid to grapevine resistance against the biotrophic oomycete Plasmopara viticola. Frontiers in Plant Science 7.

16. Han Z, Yang T, Guo Y, Cui WH, Yao LJ, Li G, Wu AM, Li JH, Liu LJ. 2021. The transcription factor PagLBD3 contributes to the regulation of secondary growth in Populus. Journal of Experimental Botany 72, 7092–7106.

17. Hankin RKS. 2005. Recreational mathematics with R: introducing the ‘magic’ package. R News, 5(1), 48–51.

18. Hu Y, Zhang J, Jia H, Sosso D, Li T, Frommer WB, Yang B, White FF, Wang N, Jones JB. 2014. Lateral organ boundaries 1 is a disease susceptibility gene for citrus bacterial canker disease. Proceedings of the National Academy of Sciences of the United States of America 111.

19. Iwakawa H, Ueno Y, Semiarti E, et al. 2002. The ASYMMETRIC LEAVES2 Gene of Arabidopsis thaliana, Required for Formation of a Symmetric Flat Leaf Lamina, Encodes a Member of a Novel Family of Proteins Characterized by Cysteine Repeats and a Leucine Zipper.

20. Jia H, Zhang Y, Orbović V, Xu J, White FF, Jones JB, Wang N. 2017. Genome editing of the disease susceptibility gene CsLOB1 in citrus confers resistance to citrus canker. Plant Biotechnology Journal 15, 817–823.

21. Jo L, Kajala K. 2024. ggPlantmap: an open-source R package for the creation of informative and quantitative ggplot maps derived from plant images. Journal of Experimental Botany 75, 5366– 5376.

22. Kassambara A. 2023. ggpubr: ‘ggplot2’ Based Publication Ready Plots.. *in press*.

23. Katoh K, Misawa K, Kuma K-I, Miyata T. 2002. MAFFT: a novel method for rapid multiple sequence alignment based on fast Fourier transform. Nucleic Acids Research, 3059–3066.

24. Koseoglou E, van der Wolf JM, Visser RGF, Bai Y. 2022. Susceptibility reversed: modified plant susceptibility genes for resistance to bacteria. Elsevier Ltd.

25. Liu J, Ma T, Liang J, Yang B, Chen S, Li X, Wu W, Lu J, Fu P. 2025. A core Plasmopara viticola effector attenuates the DNA-binding activity of bZIP transcription factor to compromise plant immunity. Plant Journal 122.

26. Long Q, Cao S, Huang G, Wang X, Liu Z, Liu W, Wang Y, Xiao H, Peng Y, Zhou Y. 2024. Population comparative genomics discovers gene gain and loss during grapevine domestication. Plant Physiology 195, 1401–1413.

27. Ma T, Chen S, Liu J, Fu P, Wu W, Song S, Gao Y, Ye W, Lu J. 2021. Plasmopara viticola effector PvRXLR111 stabilizes VvWRKY40 to promote virulence. Molecular Plant Pathology 22, 231–242.

28. Marcianò D, Ricciardi V, Marone Fassolo E, Passera A, Bianco PA, Failla O, Casati P, Maddalena G, De Lorenzis G, Toffolatti SL. 2021. RNAi of a Putative Grapevine Susceptibility Gene as a Possible Downy Mildew Control Strategy. Frontiers in Plant Science 12.

29. Nguyen LT, Schmidt HA, Von Haeseler A, Minh BQ. 2015. IQ-TREE: A fast and effective stochastic algorithm for estimating maximum-likelihood phylogenies. Molecular Biology and Evolution 32, 268–274.

30. Orduña L, Santiago A, Navarro-Payá D, Zhang C, Wong DCJ, Matus JT. 2023. Aggregated gene co-expression networks predict transcription factor regulatory landscapes in grapevine. Journal of Experimental Botany 74, 6522–6540.

31. Ovek Baydar D, Rauluseviciute I, Aronsen DR, et al. 2026. JASPAR 2026: expansion of transcription factor binding profiles and integration of deep learning models. Nucleic Acids Research 54, D184–D193.

32. Paineau M, Liang C, Cochetel N, Shivani, Figueroa-Balderas R, Thilmony R, Rumbaugh A, Cantu D. 2025. Integrative genome and transcriptome analysis identifies smoke-responsive glycosyltransferases in grapevine berries. Journal of Experimental Botany 76, 6032–6050.

33. Paradis E, Schliep K. 2019. Ape 5.0: An environment for modern phylogenetics and evolutionary analyses in R. Bioinformatics 35, 526–528.

34. Peng A, Chen S, Lei T, Xu L, He Y, Wu L, Yao L, Zou X. 2017. Engineering canker-resistant plants through CRISPR/Cas9-targeted editing of the susceptibility gene CsLOB1 promoter in citrus. Plant Biotechnology Journal 15, 1509–1519.

35. R Core Team. 2021. R: A language and environment for statistical computing. R Foundation for Statistical Computing *in press*.

36. Ricciardi V, Minio A, Massonnet M, Wittenberg AHJ, Figueroa-Balderas R, Maghradze D, Toffolatti SL, Failla O, Cantu D, De Lorenzis G. 2025. The genome of Vitis vinifera cv. Mgaloblishvili reveals resistance and susceptibility factors to downy mildew in the Rpv29 and Rpv31 loci. Horticulture Research 12.

37. Romani F, Moreno JE. 2021. Molecular mechanisms involved in functional macroevolution of plant transcription factors. Blackwell Publishing Ltd.

38. Rong M, Gao SX, Wen D, Xu YH, Wei JH. 2024.The LOB domain protein, a novel transcription factor with multiple functions: A review. Elsevier Masson s.r.l.

39. Van Schie CCN, Takken FLW. 2014. Susceptibility genes 101: How to be a good host. Annual Review of Phytopathology 52, 551–581.

40. Shi X, Cao S, Wang X, et al. 2023. The complete reference genome for grapevine (Vitis vinifera L.) genetics and breeding. Horticulture Research 10.

41. Shuai B, Reynaga-Peña CG, Springer PS. 2002. The Lateral Organ Boundaries gene defines a novel, plant-specific gene family. Plant Physiology 129, 747–761.

42. Sichel V, Sarah G, Girollet N, et al. 2023. Chimeras in Merlot grapevine revealed by phased assembly. BMC Genomics 24.

43. Thatcher LF, Powell JJ, Aitken EAB, Kazan K, Manners JM. 2012. The lateral organ boundaries domain transcription factor LBD20 functions in Fusarium wilt susceptibility and jasmonate signaling in Arabidopsis. Plant Physiology 160, 407–418.

44. Toffolatti SL, De Lorenzis G, Brilli M, et al. 2020. Novel aspects on the interaction between grapevine and Plasmopara viticola: Dual-RNA-seq analysis highlights gene expression dynamics in the pathogen and the plant during the battle for infection. Genes 11.

45. Toffolatti SL, De Lorenzis G, Costa A, et al. 2018. Unique resistance traits against downy mildew from the center of origin of grapevine (Vitis vinifera). Scientific Reports 8.

46. Wickham H. 2010. A Layered Grammar of Graphics. Journal of Computational and Graphical Statistics 19, 3–28.

47. Wu TD, Watanabe CK. 2005. GMAP: A genomic mapping and alignment program for mRNA and EST sequences. Bioinformatics 21, 1859–1875.

48. Xu C, Luo F, Hochholdinger F. 2016. LOB Domain Proteins: Beyond Lateral Organ Boundaries. Elsevier Ltd.

49. Yin X, Liu RQ, Su H, et al. 2017. Pathogen development and host responses to Plasmopara viticola in resistant and susceptible grapevines: An ultrastructural study. Horticulture Research 4.

50. Yu G, Smith DK, Zhu H, Guan Y, Lam TTY. 2017. ggtree: an r package for visualization and annotation of phylogenetic trees with their covariates and other associated data. Methods in Ecology and Evolution 8, 28–36.

51. Zhou Y, Minio A, Massonnet M, Solares E, Lv Y, Beridze T, Cantu D, Gaut BS. 2019. The population genetics of structural variants in grapevine domestication. Nature Plants 5, 965–979.

52. Zou X, Du M, Liu Y, Wu L, Xu L, Long Q, Peng A, He Y, Andrade M, Chen S. 2021. CsLOB1 regulates susceptibility to citrus canker through promoting cell proliferation in citrus. Plant Journal 106, 1039–1057.

